# Modulation of MmpS5L5 efflux pump activity alters the accumulation of bedaquiline in *Mycobacterium tuberculosis*

**DOI:** 10.64898/2026.12.02.770956

**Authors:** Caitlin E. Cunniffe, William J. Jowsey, Kate R. Harding, Gregory M. Cook, Nina Dickerhof, Matthew B. McNeil

## Abstract

*Mycobacterium tuberculosis*, the etiological agent of tuberculosis in humans, remains a leading cause of death by an infectious disease. Following FDA-approval bedaquiline became an important therapeutic for the treatment of infections caused by multidrug-resistant strains of *M. tuberculosis*. Mutations in the transcriptional regulator *rv0678* that upregulate the efflux pump MmpS5L5 are the primary mechanism of clinical bedaquiline resistance and a major threat to positive treatment outcomes. Upregulation of MmpS5L5 is thought to lower the accumulation of bedaquiline in *M. tuberculosis*. Yet, direct experimental evidence demonstrating that upregulation or inhibition of MmpS5L5 impacts bedaquiline accumulation has been largely inferential, relying primarily on shifts in drug susceptibility in different genetic backgrounds. Here, we used liquid chromatography with mass spectrometry to quantify bedaquiline within *M. tuberculosis* following inhibition or overexpression of MmpS5L5. Overexpression of MmpS5L5 through deletion of *rv0678* resulted in lower intracellular bedaquiline concentrations, whilst deletion of *mmpS5L5* enhanced bedaquiline accumulation. The calcium channel inhibitor verapamil also increased the accumulation of bedaquiline, supporting prior work that verapamil inhibits MmpS5L5 activity. Combined, this work demonstrates that the modulation of MmpS5L5 activity directly impacts the accumulation of bedaquiline, increasing our understanding of drug efflux as a mechanism of resistance in *M. tuberculosis* and supporting the value in developing MmpS5L5 pump inhibitors.

## Introduction

*Mycobacterium tuberculosis*, a bacterium responsible for over 1 million deaths in 2024, remains the leading cause of mortality due to a single pathogen^1^. *M. tuberculosis* has evolved resistance to all clinically relevant antimicrobials, including bedaquiline (BDQ) which was FDA-approved in 2012 for use against multidrug-resistant (MDR) strains^2^. BDQ is an ATP synthase inhibitor that binds the c-subunit and at the interface between the a- and c-subunits to block its rotational catalysis^3,4^. While mutations in the target gene *atpE* typically confer high-level BDQ resistance, clinical resistance is primarily caused by low-level resistance-conferring mutations in *rv0678*^2,5^. Rv0678 is a transcriptional repressor of the mycobacterial operon encoding the membrane protein small 5 (*mmpS5*) and mycobacterial membrane protein large 5 (*mmpL5*). Loss of function mutations in *rv0678* lead to upregulation of MmpS5L5 and low-level (typically 2-8-fold) resistance to BDQ^6^. Concerningly, *rv0678* mutations have also been observed in BDQ-naïve patients^7^. Upregulation of MmpS5L5 is thought to provide resistance by reducing the accumulation of bedaquiline in *M. tuberculosis*, leading to reduced efficacy and a resistance phenotype. However, despite the clinical importance of BDQ-resistance, the impact of MmpS5L5 levels on BDQ concentration have been inferential, relying on shifts in drug susceptibility in different genetic backgrounds.

Here we report on the use of liquid chromatography-mass spectrometry (LC-MS/MS) to directly measure the accumulation of BDQ following modulation of MmpS5L5 activity. Specifically, we demonstrate that upregulation of MmpS5L5 in a *rv0678* mutant reduced BDQ accumulation, whilst genetic deletion of *mmpS5L5* increased BDQ accumulation. The calcium channel blocker verapamil increased BDQ accumulation, supporting recent studies highlighting that verapamil is an on-target inhibitor of MmpS5L5 efflux activity. We also demonstrate that loss of the closely related efflux pump, MmpS4L4 does not impact bedaquiline accumulation. Combined, these results demonstrate that modulation of MmpS5L5 activity directly impacts BDQ accumulation, providing fundamental insights into the mechanisms of drug resistance whilst highlighting the potential clinical value of resistance-evading BDQ derivatives or direct efflux pump inhibitors.

## Results

### Deletion of MmpS5L5 increases BDQ accumulation in *M. tuberculosis*

To determine if MmpS5L5 activity directly impacts BDQ accumulation, we monitored BDQ concentrations using LC-MS/MS. Specifically, *M. tuberculosis* strain mc^2^6206 was grown in liquid media with BDQ for three hours prior to cell harvesting, lysis and detection by LC-MS/MS. We focused on a three hour exposure as BDQ is bacteriostatic within the first three hours, so should be accumulating but not invoking cell death^8^. Under these conditions we detected proportional dose-dependent increases in BDQ concentrations in bacterial cell extracts ranging from 1.7 ng/mL (0.003 µM) to 767.0 ng/mL (1.4 µM) following exposure to BDQ ranging from 0.1 × MIC (0.015 µM) to 300.0 × MIC (45 µM) (Figure 1A). BDQ challenge over this time course had no effect on viability (Figure 1B). To determine the role of the MmpS5L5 efflux pump on BDQ accumulation, we compared BDQ accumulation in WT *M. tuberculosis* mc^2^6206, a strain lacking MmpS5L5 (Δ*mmpS5L5*) and a strain lacking the transcriptional repressor *rv0678* (Δ*rv0678*) leading to MmpS5L5 overexpression. Consistent with prior antimicrobial susceptibility assays^9-11^, Δ*mmpS5L5* had a 32-fold increase in sensitivity to BDQ, whilst Δ*rv0678* had a 4-fold reduction in sensitivity (Figure 1C). When challenged with increasing BDQ concentrations, both Δ*mmpS5L5* and Δ*rv0678* had a dose dependent increase in BDQ accumulation, yet the detectable amount of BDQ was higher than the WT strain in Δ*mmpS5L5* and lower than the WT strain Δ*rv0678* (Figure 1D). Specifically, when exposed to 3.0 × the WT BDQ MIC (0.45µM), BDQ accumulation in cellular extracts was five-fold greater in Δ*mmpS5L5* (84 ng/mL (0.15 µM) vs 18 ng/mL (0.032 µM) for the WT) and two-fold lower in Δ*rv0678* relative to the WT strain (i.e. 8 ng/mL (0.014 µM) vs 18 ng/mL (0.032 µM) for the WT) (Figure 1D). No difference in viability was observed in any strain over this time course (Figure 1E). Complementation of Δ*mmpS5L5* via expression of *mmpS5L5* from an *hsp60* promoter both reduced the sensitivity to and accumulation of BDQ back to WT levels (Figure 1F-H). In conclusion, this data provides direct evidence that MmpS5L5 activity modulates BDQ accumulation in *M. tuberculosis*.

**Figure 1:**
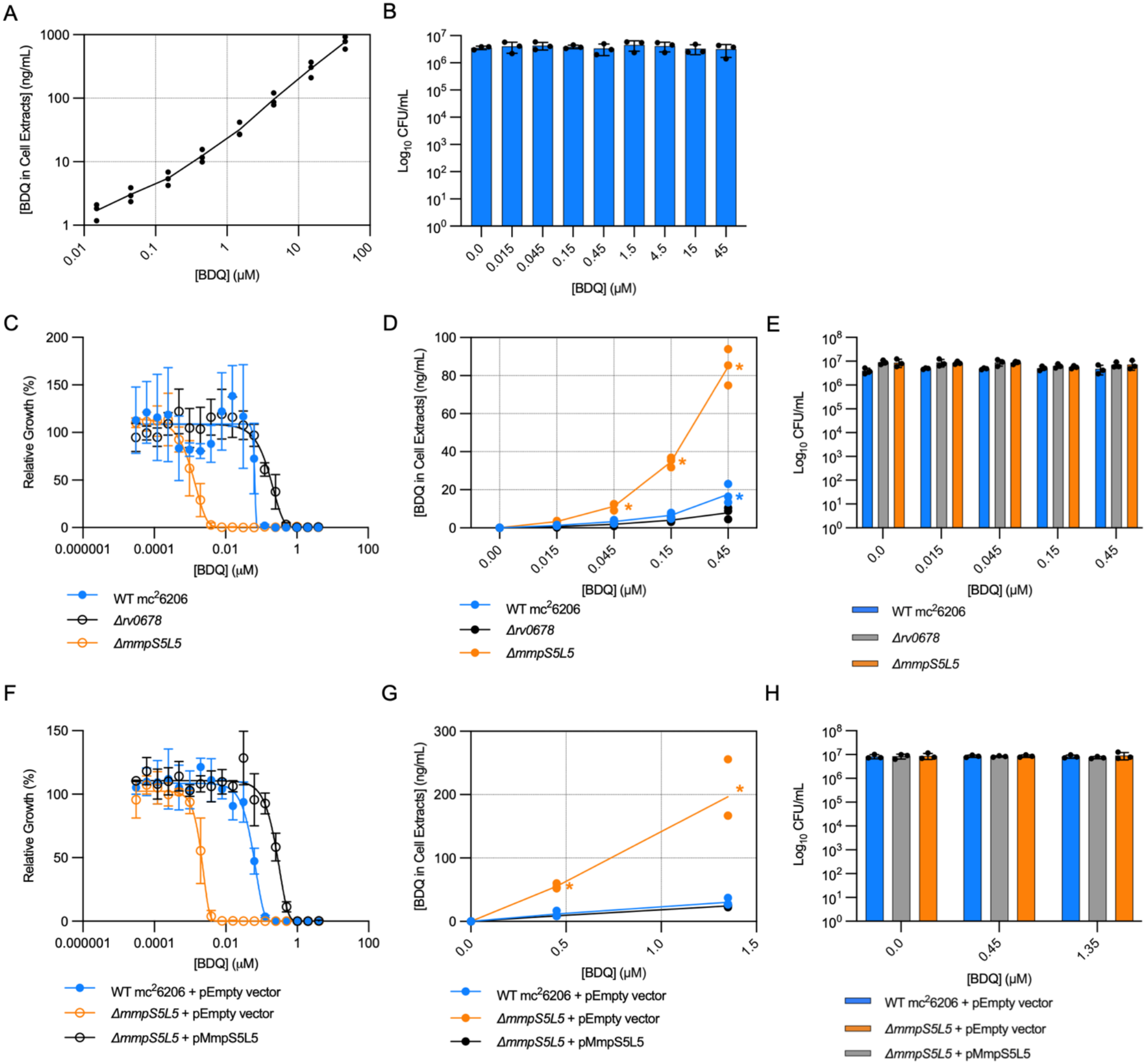
MmpS5L5 effects BDQ accumulation in *M. tuberculosis*. (**A**) LC-MS/MS-measured BDQ concentrations from WT mc^2^6206 bacterial extracts following BDQ challenge for 180 min. Circles show the concentration of BDQ detected in cell extracts from three replicates (n=1). (**B, E, H**) Viability of *M. tuberculosis* strains under BDQ concentrations tested for BDQ accumulation. Bars show the mean CFU/mL value from three replicates. Error bars show standard deviation. **(C and F)** BDQ dose response curves from MIC assays of the WT mc^2^6206, Δ*mmpS5L5* and Δ*rv0678* strains (**C**) without and (**F**) with complementation of *mmpS5L5* from a *hsp60* promotor. Circles show the mean percent growth relative to no compound controls from at least three replicates. Error bars show standard deviation (n≥3). **(D and G)** LC-MS/MS-measured BDQ concentrations from bacterial extracts of WT mc^2^6206, Δ*mmpS5L5* and Δ*rv0678* strains (**D**) without and (**G**) with complementation of *mmpS5L5* from a *hsp60* promotor after BDQ challenge for 180 min. Circles show the concentration of BDQ detected in cell extracts from three replicates. * = *p*<0.05 relative to WT as per Dunnett’s multiple comparisons test following 2-way ANOVA (D) or ordinary one-way ANOVA (G) using GraphPad Prism version 11.1.0. Cell-associated BDQ concentrations detected in extracts were normalized to 1 mL of culture at an OD_600_ of 1 (n≥2).

### The MmpS5L5 inhibitor verapamil increases BDQ accumulation

The calcium channel blocker verapamil potentiates the activity of BDQ, with recent reports suggesting that verapamil-mediated potentiation of BDQ is via inhibition of MmpS5L5 activity rather than disruption of the proton motive force^9,12^. We hypothesized that as BDQ accumulation increased in Δ*mmpS5L5*, inhibition of MmpS5L5 by verapamil and the associated BDQ potentiation should be driven by increased BDQ accumulation. However, this is contrary to published data showing that verapamil has no impact on BDQ accumulation in *M. tuberculosis*^12^. To address these contrasting findings, we first determined synergy between BDQ and verapamil. Concentrations of 33 and 100 µM of verapamil produced a 4 and 8-fold increase in BDQ efficacy, respectively, against WT *M. tuberculosis* mc^2^6206 (Figure 2A). At 100 µM, verapamil also reduced the BDQ MIC of Δ*rv0678* 4-fold, suggesting that pharmacological inhibition of MmpS5L5 could reverse efflux mediated drug resistance (Figure 2A).

**Figure 2:**
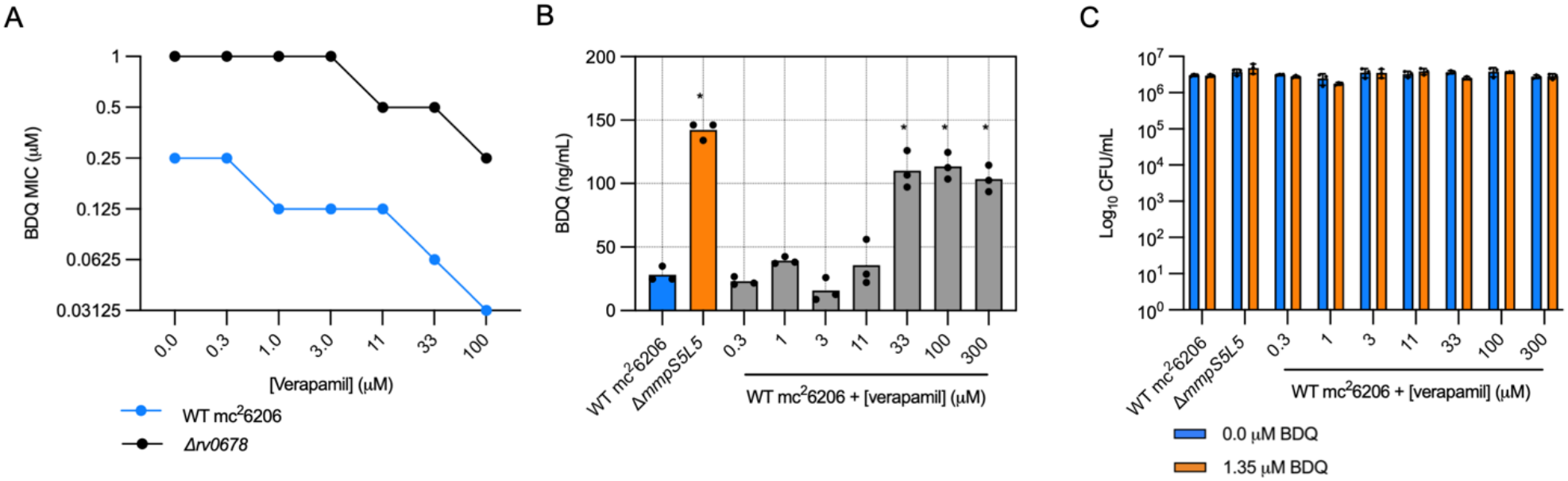
Verapamil synergizes with BDQ by increasing BDQ accumulation. (**A**) Changes in BDQ MIC in MIC synergy assays with titrations of verapamil and BDQ against WT mc^2^6206 and Δ*rv0678*. Circles show the mean MIC of duplicate plates from two replicates (n≥2). (**B**) LC-MS/MS-measured BDQ concentrations from bacterial extracts following challenge with 9 × the WT BDQ MIC (1.35 µM) in the presence of increasing concentrations of verapamil for 180 min. Bars show the mean from 3 replicates shown as circles. * = *p*<0.05 relative to WT as per Dunnett’s multiple comparisons test following ordinary one-way ANOVA using GraphPad Prism version 11.1.0. Cell-associated BDQ concentrations detected in extracts were normalized to 1 mL of culture at an OD_600_ of 1 (n=1 for 0.3-11 µM, n≥2 for 33-300 µM). (**C**) Viability of WT mc^2^6206 under the conditions tested for BDQ accumulation. Bars show the mean CFU/mL value from 3 replicates shown as circles. Error bars show standard deviation.

To test whether the synergy between verapamil and BDQ was driven by increased BDQ accumulation, we exposed WT mc^2^6206 and Δ*mmpS5L5* to 9.0 × BDQ MIC (i.e. 1.35 µM) and increasing verapamil concentrations from 0.3-300 µM. Cultures were exposed to both compounds simultaneously for three hours prior to harvesting, lysis and detection by LC-MS/MS. Concentrations of ≤11 µM verapamil had no impact on BDQ accumulation (Figure 2B), consistent with either no or a low two fold shift in BDQ MIC (Figure 2A). Conversely, verapamil concentrations of ≥33 µM which had synergistic interactions increasing BDQ efficacy 4-8 fold, increased BDQ accumulation approximately 4-fold (i.e. from 28 to 113 ng/mL (0.051 to 0.204 µM) BDQ with 100 µM verapamil) (Figure 2B). This increase in BDQ accumulation observed with verapamil was approximately 1.25-fold lower relative to the genetic deletion of *mmpS5L5* (Figure 2B). No difference in viability was observed in any strain over the time course (Figure 2C). In conclusion, verapamil-mediated inhibition of MmpS5L5 activity leads to an increase in BDQ accumulation.

### The MmpS4L4 efflux pump does not impact BDQ accumulation

MmpS4L4 is a structural homologue of MmpS5L5 that is reported to be functionally redundant with MmpS5L5 for siderophore and xenobiotic export^11,13,14^. We hypothesized that if MmpS4L4 was functionally redundant for BDQ export, then deletion of the MmpS4L4 efflux pump would increase sensitivity to and accumulation of BDQ. In contrast to Δ*mmpS5L5*, the deletion of *mmpS4L4* (Δ*mmpS4L4*) had no impact on BDQ susceptibility, with a WT strain mc^2^6206-like MIC in susceptibility assays (Figure 3A). Furthermore, the deletion of *mmpS4L4* did not impact BDQ accumulation, with levels of BDQ comparable to those detected in the WT strain (i.e. WT 35 ng/mL (0.063 µM) vs 28 ng/mL (0.051 µM) for Δ*mmpS4L4*), whilst Δ*mmpS5L5* had an approximately 4.5-fold increase in BDQ accumulation (i.e. 142 ng/mL (0.26 µM) vs 35 ng/mL (0.063 µM) for WT) (Figure 3B). No difference in viability was observed in any strain over this time course (Figure 3C). In conclusion, under the conditions tested, MmpS4L4 is not functionally redundant with MmpS5L5 for BDQ efflux.

**Figure 3:**
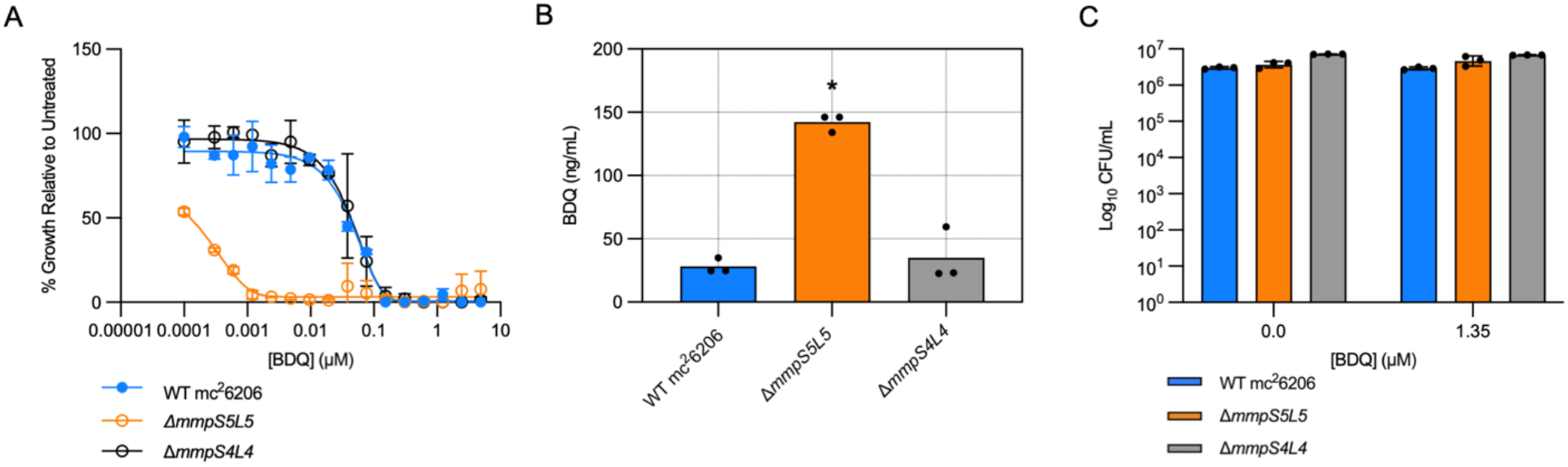
The MmpS4L4 efflux pump does not impact BDQ accumulation: (**A**) BDQ MIC assay of WT, Δ*mmpS5L5 and* Δ*mmpS4L4*. Circles show the mean percent growth relative to no compound controls from three replicates. Error bars show standard deviation (n≥2). (**B**) LC-MS/MS-measured BDQ concentrations from bacterial extracts following challenge with 9 × the WT BDQ MIC (1.35 µM) for 180 min. Bars show the mean from 3 replicates shown as circles. * = *p*<0.05 relative to WT as per Dunnett’s multiple comparisons test following ordinary one-way ANOVA using GraphPad Prism version 11.1.0. Cell-associated BDQ concentrations detected in extracts were normalized to 1 mL of culture at an OD_600_ of 1 (n = 1). (**C**) Viability of *M. tuberculosis* strains under the BDQ concentration tested for BDQ accumulation. Bars show the mean CFU/mL value from 3 replicates shown as circles. Error bars show standard deviation. The WT mc^2^6206 and Δ*mmpS5L5* data shown in panels 3B/3C are the same as shown in panels 2B/2C.

## Discussion

Here we report that modulation of MmpS5L5 efflux pump activity has a direct impact on the accumulation of BDQ in *M. tuberculosis*. Specifically, inactivation of the transcriptional regulator *rv0678* and upregulation of *mmpS5L5* reduced BDQ accumulation, whilst deletion of *mmpS5L5* and pharmacological inhibition of MmpS5L5 both increased BDQ accumulation. Together, these data provide mechanistic evidence for (i) how *rv0678* mutations lead to BDQ resistance in clinical settings, (ii) the hypersensitivity of *mmpS5L5* deletion mutants to BDQ, and (iii) the verapamil-mediated potentiation of BDQ. Importantly the verapamil-mediated increase in accumulation of BDQ was proportional to synergistic interactions and supports recent evidence that verapamil is an on-target inhibitor of MmpS5L5 activity^9^. The BDQ accumulation assay reported here may have limited sensitivity in detecting small, nuanced changes in BDQ levels as we were (i) unable to discriminate increased BDQ accumulation for verapamil concentrations that caused a 2-fold increase in BDQ efficacy (i.e. 1-11 µM), and (ii) we were unable to discriminate differences in BDQ accumulation for high concentrations of verapamil that caused either a 4 (i.e. 33 µM) or 8 (100 µM) fold increase in BDQ efficacy. Alternatively, this could suggest that verapamil potentiates BDQ through multiple mechanisms, one of which is BDQ accumulation. Furthermore, we demonstrate that MmpS4L4 is not functionally redundant for MmpS5L5 in regard to BDQ export, thereby simplifying the future development of a BDQ-synergizing efflux pump inhibitor.

This experimental platform for detecting BDQ accumulation will be a valuable tool for ongoing investigations into MmpS5L5 function and the development of inhibitors targeting drug efflux. There are key methodological differences between this study and previous attempts to demonstrate verapamil’s impact on BDQ accumulation^12^. Specifically, cell harvesting at a lower OD_600_ (∼0.8 vs 4.0) and longer incubation time (180 vs 30 minutes) in this current study have likely made key contributions by possibly increasing the BDQ molecules per cell and for allowing additional time for BDQ to enter within cells. In conclusion, this study highlights that by understanding the mechanistic basis for antimicrobial resistance we can identify unique therapeutic opportunities for the development of adjuvants and synergizing drug combinations. This study supports the ongoing clinical evaluation of verapamil, and other chemical scaffolds, as MmpS5L5 inhibitors and BDQ potentiators. Given the role of MmpS5L5 in exporting diverse clinically-relevant substrates, there is the potential for MmpS5L5 inhibitors to have broad clinical utility and multiple pathways towards improving treatment outcomes for patients.

## Materials and Methods

### Bacterial strains and growth conditions

The attenuated avirulent *M. tuberculosis* strain mc^2^6206 (H37Rv derived, Δ*panCD*, Δ*leuCD*) was used in this study^15,16^. All strains were grown and maintained at 37 °C in Middlebrook 7H9 liquid medium or on 7H11 solid medium supplemented with OADC (0.005% oleic acid, 0.5% BSA (pH-scientific #PH100), dextrose (0.2% v/v), 0.085% catalase), pantothenic acid (25 µg/mL) and leucine (50 µg/mL). Strains transformed with complementation plasmids were additionally supplemented with kanamycin (20 µg/mL). Tyloxapol (0.05% v/v) was supplemented to liquid medium only. All cultures were incubated at 37°C and maintained in 10 mL of 7H9 broth in T25 culture flasks.

### BDQ exposure and metabolite extractions from whole cell lysates

Mid-log phase growing *M. tuberculosis* cultures were inoculated to an OD_600_ of 0.05 in 10 mL of 7H9 broth in T25 flasks and grown at 37°C for 7 days without shaking to an OD_600_ of ∼0.8. Once an OD_600_ of ∼0.8 was reached cultures were treated with either dimethyl sulfoxide (DMSO)-only (BDQ solvent), varying concentrations of verapamil (Cayman Chemical #14288), and/or varying concentrations of BDQ (Selleck Chemicals #S5623) from 0.1-300× the WT MIC of 0.15 µM. Treated cultures were incubated for 3 h at 37°C, without shaking. After 3 h, 100 µL of each sample was transferred to a 96-well flat-bottomed microtitre plate to determine viability by plating onto 7H11 agar following established methods^15^. The remaining culture was harvested via centrifugation at 3,220 × g for 10 min at 20-22°C and resuspended in an equal volume of chilled 1× phosphate buffered saline (PBS) with 0.05% tyloxapol. This wash step was performed twice, with the resulting pellet resuspended in 10 mL 1× PBS + 0.05% tyloxapol. A volume equivalent to 5 mL of culture at an OD_600_ of 1 (e.g. 6.25 mL if the culture had an OD_600_ of 0.8) was filtered using hydrophilic 0.22 µm polyvinylidene difluoride (PDVF) membranes (MilliporeSigma, #GVWP02500) placed on a vacuum filtration unit (3-place vacuum manifold MilliporeSigma, #XX2504735; Thomas Industries, #917CD18; MilliporeSigma, #XX1012514; MilliporeSigma, #XX1012502). Cells were collected on the filter membrane and funnel walls were rinsed with an equivalent volume of chilled 1× PBS supplemented with 0.05% tyloxapol when the sample had fully run through. Each cell-laden filter membrane was placed into a pre-chilled 2 mL screw-cap tube (Thermo Scientific™, #3488NK) containing 200 µL of 0.1 mm silica beads (BioSpec, #11079101z) and 1 mL of 1:1 (v/v) methanol:acetonitrile. Tubes were inverted five times to dislodge the harvested bacteria before being placed on ice. At 4°C, each culture was beat-beaten at 4,800 rpm for 30 seconds in a BioSpec Products Mini-beatbeater-1. Samples were rested on ice for a further 30 seconds before repeating this cycle a total of three times. Cell lysates were centrifuged at 13,000 × g for 10 minutes at 4°C, and 500 µL of the supernatant was transferred to a 0.2 µM Spin-X filter column (Corning Incorporated, #8169), followed by centrifugation at 13,000 × g for 3 minutes. The flow through (350 µL) was stored at -80°C before evaporating to dryness using an Eppendorf Concentrator 5301 at 30°C immediately prior to shipment to the mass spectrometry facility.

### Liquid chromatography-mass spectrometry for BDQ detection

Samples were resuspended in 350 µL of 1:1 (v/v) methanol:acetonitrile, sonicated for 5 minutes, and centrifuged at 12,000 × g for 5 minutes at 20-22°C. The supernatant was diluted 1/20, 1/200 or 1:2000 using 1:1 (v/v) methanol:acetonitrile to ensure that BDQ concentrations fell within the linear range of the detection method. Two microlitres were injected for analysis by liquid chromatography–tandem mass spectrometry (LC–MS/MS) using an Agilent 1290 Infinity LC System (Agilent Technologies, Santa Clara, CA, USA) interfaced with a 6500 Qtrap (Sciex, Framingham, MA, USA). Samples were separated on a ZORBAX Eclipse Plus C18 column (2.1 x 50mm, 1.8 µm; Agilent Technologies), running a linear gradient from 95% A (water, 0.1% formic acid) / 5% B (acetonitrile, 0.1% formic acid) to 90% B over 5 min at a flow rate of 200 µL/min and 60 °C. The 6500 Qtrap was operated in positive ionization, multiple reaction monitoring (MRM) mode with the ion spray voltage and source temperature set to 4500 V and 400 °C, respectively. The quantifier transition was selected based on a previously published method (*m/z* 555.1->58.1), while a second transition (*m/z* 555.1 -> 523.10) was monitored as the qualifier transition^17^. The collision energies for the two transitions were 91 and 20 V, respectively, with declustering potential and collision cell exit potential set to 116 and 8 V, respectively, for both transitions. Samples were injected alongside BDQ standards (0.0625–4 ng/mL). The peak area of BDQ, eluting at approximately 4.9 min, was determined and used to interpolate BDQ concentrations in samples from the standard curve. BDQ concentrations in the original extracts were calculated by accounting for sample dilution and normalised to the equivalent of 1 mL of culture at an OD_600_ of 1.

### Minimum inhibitory concentration assays

MIC assays were used to determine the minimum concentration of BDQ that inhibits growth of *M. tuberculosis* mc^2^6206 strains, as previously described^15^. Briefly, microtitre plates were incubated for 10 days at 37°C without shaking. Following incubation, OD_600_ was determined using the Thermo Scientific™ Multiskan™ FC Microplate Photometer plate reader. MIC was determined using the “Gompertz Equation for MIC Determination” analysis function of GraphPad Prism following the conversion of OD_600_ values to the percentage of growth relative to the no compound control wells after subtracting the average background OD_600_ reading.

Synergistic interactions between BDQ and verapamil were identified using a checkerboard assay. To two 96-well flat bottom microtitre plates, 150 µL of 7H9-OADC was added to all wells of columns 1 and 12 as background control wells. Verapamil was added at twice the desired concentration to 10 mL aliquots of 7H9-OADC. Two BDQ-only controls were prepared, where DMSO was added at a volume equivalent to that added at the highest concentration of verapamil. 75 µL of each prepared verapamil aliquot was dispensed into columns 3-11 of the first plate and 2-11 of the second plate. The no verapamil controls were dispensed in rows A and B, then the lowest verapamil concentration was dispensed in row C and so on to row H, which contained the highest verapamil concentration.

To 1 mL of each media+verapamil concentration, twice the starting concentration of BDQ was added. To column 2 of the first plate, 150 µL of the appropriate verapamil concentration supplemented with BDQ was added. A two-fold serial dilution of BDQ was performed down both plates by transferring 75 µL from rows A-H of column 2, to column 9, of the first plate then column 2 to column 9 of the second plate. Column 10 was a verapamil-only control and column 11 was an no compound control on each plate. Appropriate strains of mc^2^6206 *M. tuberculosis* were grown to mid-log phase and inoculated to an OD_600_ of 0.01 in a 96-well deep-well plate. To each well in columns 2-11 of both plates, 75 µL of 0.01 OD_600_-adjusted culture was added to achieve a final starting OD_600_ of 0.005. Plates were incubated for 10 days at 37°C without shaking. Following incubation, OD_600_ was determined using the Thermo Scientific™ Multiskan™ FC Microplate Photometer plate reader. MIC was determined as the concentration of BDQ present in the well where the average percentage of growth relative to verapamil-only control wells was less than 10% after subtracting the average background OD_600_ reading.

### Generation of *M. tuberculosis* mc^2^6206 knockout strains

Oligo-mediated recombineering was used to delete *mmpS5L5, rv0678* and *mmpS4L4* from a WT strain of *M. tuberculosis* mc^2^6206, creating the strains Δ*rv0678*, Δ*mmpS5L5* and Δ*mmpS4L4*^18^. Briefly, WT mc^2^6206 cells containing the pKM461 (Kanamycin (Kan)^R^) plasmid were grown in 7H9 media to an OD_600_ of approximately 0.4-0.6. Anhydrotetracycline (ATc) (at final concentration of 500 ng/mL), to induce the expression of the Che9C annealase and Bxb1 integrase, and glycine (at final concentration of 0.2 M) were added and cultures were incubated for 16 hours/overnight at 37°C without shaking. Electrocompetent cells were prepared as previously described^10^. To 380 µL of electrocompetent cells, 200 ng of the pKM464 (Hygromycin (Hyg)^R^) integrative knockout plasmid was co-electroporated with 1 µg/mL of the *attP* site-containing oligo targeting *mmpS5L5* (CCAGACCGGCGTGAACTTCATGCGGCAGAGGCGGAGGGCGATGATTGGAACTCTCAAGCGTGCCTGGATAGGTTTGTCTGGTCAACCACCGCGGTCTCAGTGGTGTACGGTACAAACCGCATCGGCACGGACCTTCGCCTTGGTCTGAGCCGTACCCGCCTAAAGCGTGTCGCCCTGTTCGGCCCGAG) or *rv0678* (CGTCTTGCTCGCCACCTCGGTCAGATTGCGAGGTTGCTCATCAGTCGTCCTCTCCGGTTCGCTGGCTGTAGGTTTGTACCGTACACCACTGAGACCGCGGTGGTTGACCAGACAAACCCATCTGATCGACCCCGTCGTTGACGCTCACAAGTTTCACTGTACTCTGAAATCTGTGACGTTCGGTATGC) or *mmpS4L4* (TACCACTGCCAACCGGTGAAGGGGATCTGAGATTTTCAAGGTGCTAATGCGGACTTGGATTCCACTGGTCGGTTTGTCTGGTCAACCACCGCGGTCTCAGTGGTGTACGGTACAAACCTTGGCGATGAGCAGCGACCGCCTCGGCTGAACCGCCCGTCCGTCTAGCCGGCCGCTCCGAATACAGGATG). Cells were recovered in 5 mL 7H9 media in T25 flasks without antibiotics for 48 hours at 37°C without shaking. Recombinant cells were harvested by centrifugation at 3,220 × g for 10 minutes at 20-22°C with dilutions from 10^0^-10^-3^ plated onto 7H11-OADC agar supplemented with 50 µg/mL Hyg. Hyg^R^ colonies were selected, following ∼3 weeks incubation at 37°C, and inoculated into 10 mL 7H9 media supplemented with 50 µg/mL Hyg. Resulting clones were screened for the absence of the appropriate gene using polymerase chain reaction (PCR) where primers were designed to bind to pKM464 and the flanking target gene (forward primer AGATCGCCTTCGACAGGATC or ACCACAGGCCAATCGCCGTC with reverse primer ACACCGGAGGCCAACTCTGT or ACCACGGTGATTCTGAACCG for *mmpS5L5*, or forward primer TCATTCTGGGGATGAACGGT or ACGATCATCGCCGCGCTGTC with reverse primer TGACGGTGCTTGCGGCTGAG or AAGGCTCAGTCAAGCATCAC for *rv0678*, or forward primer CCAGAGGATAACGCACA with reverse primer GATAGGTTCGGTCGTTGT for *mmpS4L4*). A combination of sanger and whole genome sequencing were used to confirm the absence of the *mmpS5* + *mmpL5, rv0678* or *mmpS4* + *mmpL4* genes. Upon confirmation of successful gene deletion, to cure strains of the deletion plasmid pKM464, Δ*rv0678*, Δ*mmpS5L5* and Δ*mmpS4L4* strains not yet cured of the Kan selectable plasmid pKM461 were made electrocompetent, transformed with pKM512 and selected on 7H11 agar containing zeocin (25 µg/mL). pKM512 replaces pKM464 integrated in the genome. Zeocin positive colonies were picked into 10 mL 7H9 media, grown to an OD_600_ of 1, harvested by centrifugation, washed twice in 7H9 media lacking antibiotics, and finally resuspended in 5 mL 7H9 media lacking antibiotics. One mL of resuspended culture was added to 9 mL of 7H9 media in a T25 flask that also contained ATc at a final concentration of 500 ng/µL, grown for 48-72 hrs at 37°C without shaking, harvested by centrifugation and plated onto 7H11 agar containing 3% sucrose. 48 colonies were selected and outgrown in 1 mL volumes in 7H9 broth in a 24 well plate. Colonies that were kanamycin, hygromycin, and zeocin sensitive and sucrose resistance were identified and selected for verification by both sanger and whole genome sequencing.

When required, the WT and cured mutants were made electrocompetent, transformed with either a MmpS5L5 complementation plasmid (i.e. pMBM12^10^) that expresses *mmpS5L5* from a constitutive *hsp60* promoter or an empty vector control (i.e. pMV306HNK) and plated onto 7H11 agar containing Kan (20µg/mL).

## Acknowledgements

We thank members of the Department of Microbiology and Immunology 6th floor and Department of Biochemistry for helpful discussions.

## Author Contributions

MM and ND conceived and designed the project. CC, WJ, KH and ND performed the experiments. CC, ND and MM analysed and interpreted the data. CC and MM wrote the manuscript with input from all other authors.

